# Taurine-Tubulin in Rodent Tissues

**DOI:** 10.64898/2026.12.08.771719

**Authors:** Dan L Sackett

## Abstract

Taurine is an abundant non-proteinogenic amino acid widely distributed in the mammalian body. While not incorporated into proteins through usual protein synthesis, it has been shown by mass spectrometry to be covalently incorporated as a post-translational modification (PTM) to the carboxy-terminus (C-terminus) of detyrosinated alpha-tubulin from avian erythrocytes. In order to examine the wider occurrence of taurine-tubulin, an antibody was developed that recognizes the peptide corresponding to the taurinated C-terminus of alpha tubulin. Using this antibody, we show that taurine-tubulin is distributed in a variety of organ systems or cell types throughout the rodent body, especially in muscles and nervous system. Comparing this with the distribution of de-tyrosinated (de-tyr)-tubulin, we find the distribution of these two PTMs are distinct, although overlapping.

## Introduction

Taurine is an important amino acid, and is the most abundant free amino acid in the mammalian body (1). It is involved in a wide variety of physiological contexts, including osmoregulation, regulation of mitochondrial oxidative phosphorylation, anti-oxidant and anti-inflammatory action, and possibly a role in aging (2-5). Taurine (2-aminoethanesulfonic acid) is not a standard amino acid but an amino sulfonic acid, classed as a non-proteinogenic amino acid not found covalently incorporated into proteins. It is abundant in all animals, and many single-celled eukaryotes, but it occurs in low abundance – or is nearly absent - in plants (6). In mammals it is abundant in electrically excitable and high metabolic tissues such as skeletal muscle, heart, brain and central nervous system, retina, and white blood cells. Most human cells contain 5-50 mM taurine (3, 5).

Although the abundance of taurine and its non-incorporation into proteins have long been accepted, an exception to the latter has been reported. Taurine was found to be covalently added to the alpha-tubulin C-terminus in tubulin from chicken erythrocytes (7), representing a unique post-translational modification (PTM) of tubulin, and indeed of any protein.

Tubulin is the heterodimeric subunit of microtubules. Both the alpha- and beta-monomers consist of a globular component, and a C-terminal, intrinsically disordered, negatively charged “tail” of 9-25 residues (in humans) that protrudes from the dimer surface and from the outer surface of the polymerized microtubule (8-10). The C-terminal tails (CTT) contain the most diverse sequences in the otherwise very conserved tubulin molecules. These sequences distinguish the multiple isotypes of alpha- and beta-tubulin, and are also the site of most of the PTMs of tubulin (11-14). A significant PTM of alpha tubulin occurs at the C-terminus of the protein. Most alpha-tubulins terminate in a Tyrosine, which can be removed by specific carboxypeptidases when the protein is incorporated into a microtubule, leaving a de-tyrosinated (de-tyr) tubulin in place. When this dimer is released into solution by microtubule depolymerization, tyrosine can be added back by tubulin-tyrosine ligase. This cycle of detyrosination and retyrosination is found throughout eukaryotes, presumably reflecting an importance that has only been partially explained (12, 13).

Using mass spectrometry, we demonstrated that purified avian erythrocyte tubulin contains taurine as a covalent PTM, added to the C-terminus of de-tyr alpha tubulin (7). We also found that it was not a PTM in purified mammalian brain tubulin. We wished to explore the distribution of this PTM, which we refer to as taurine-tubulin. In this work we report the distribution of taurine-tubulin in mammals using an antibody that recognizes the terminal alpha tubulin CTT sequence with taurine as terminus.

## Results and Discussion

The antibody used to explore taurine-tubulin distribution is an antigen-purified polyclonal rabbit antibody, raised against the C-terminal sequence of human TUBA1A, with taurine replacing tyrosine as the terminal residue: -EGEEEGEE-taurine. Since the antibody was raised against a peptide, it was expected to react with denatured protein, as on a Western blot. We tested this as shown in Figure 1. Bovine serum albumin (BSA) was used as a carrier, and the CTT peptide, terminating in tyrosine or terminating in taurine, was covalently linked to it prior to electrophoresis into an SDS gel and blotting. It is clear that the antibody reacts with the BSA-peptide construct terminating with taurine, but not with an identical construct terminating with tyrosine. As an additional check, we included purified chicken erythrocyte tubulin and purified rat brain tubulin on the blot and observed that the antibody reacted with the chicken erythrocyte tubulin but not the brain tubulin, while the pan-alpha tubulin antibody DM1A reacted with both. This result is expected from our mass spectrometry results which showed that chicken tubulin but not rat brain tubulin contained terminal taurine. We conclude that the antibody reacts selectively with taurine-tubulin.

**Figure 1.**
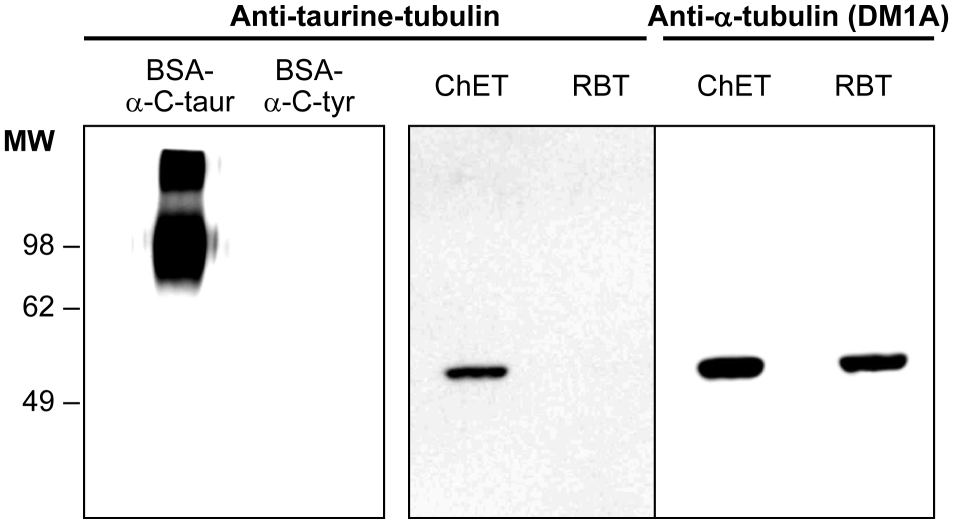
Western blots demonstrate the specificity of the anti-taurine-tubulin antibody. BSA conjugated with TUBA1A C-terminal sequence terminating with taurine or tyrosine. The antibody only reacts with the taurine-terminated conjugate. Also Chicken Erythrocyte tubulin (ChET) or Rat Brain tubulin (RBT) were electrophoresed in adjacent wells and probed with anti-taurine-tubulin antibody and with anti-alpha tubulin (DM1A) antibody. Anti-taurine antibody only recognizes the ChET, while DM1A recognizes both ChET and RBT.

Next, the tissue distribution of taurine-tubulin was probed using a commercially prepared Western blot of rat tissues (Figure 2), which we probed with the anti-taurine-tubulin antibody (Figure 2A) or the anti-alpha tubulin antibody DM1A (Figure 2B). Several things are clear from this blot. First, the anti-taurine-tubulin antibody only stains tubulins – the specificity is comparable to DM1A, an established antibody specific to alpha tubulin. There are a number of minor bands labeled with both antibodies, all lower in molecular weight than tubulin, which we attribute to proteolysis of tubulin during sample preparation. Second, not all tissues have taurine-tubulin. The main tissues with taurine-tubulin on this blot are brain, heart, kidney, and skeletal muscle. Skeletal muscle contains three bands: the middle one corresponds to the band labeled with DM1A, the lower band is possibly a proteolysis product of tubulin, and we do not have an explanation for the upper band.

**Figure 2.**
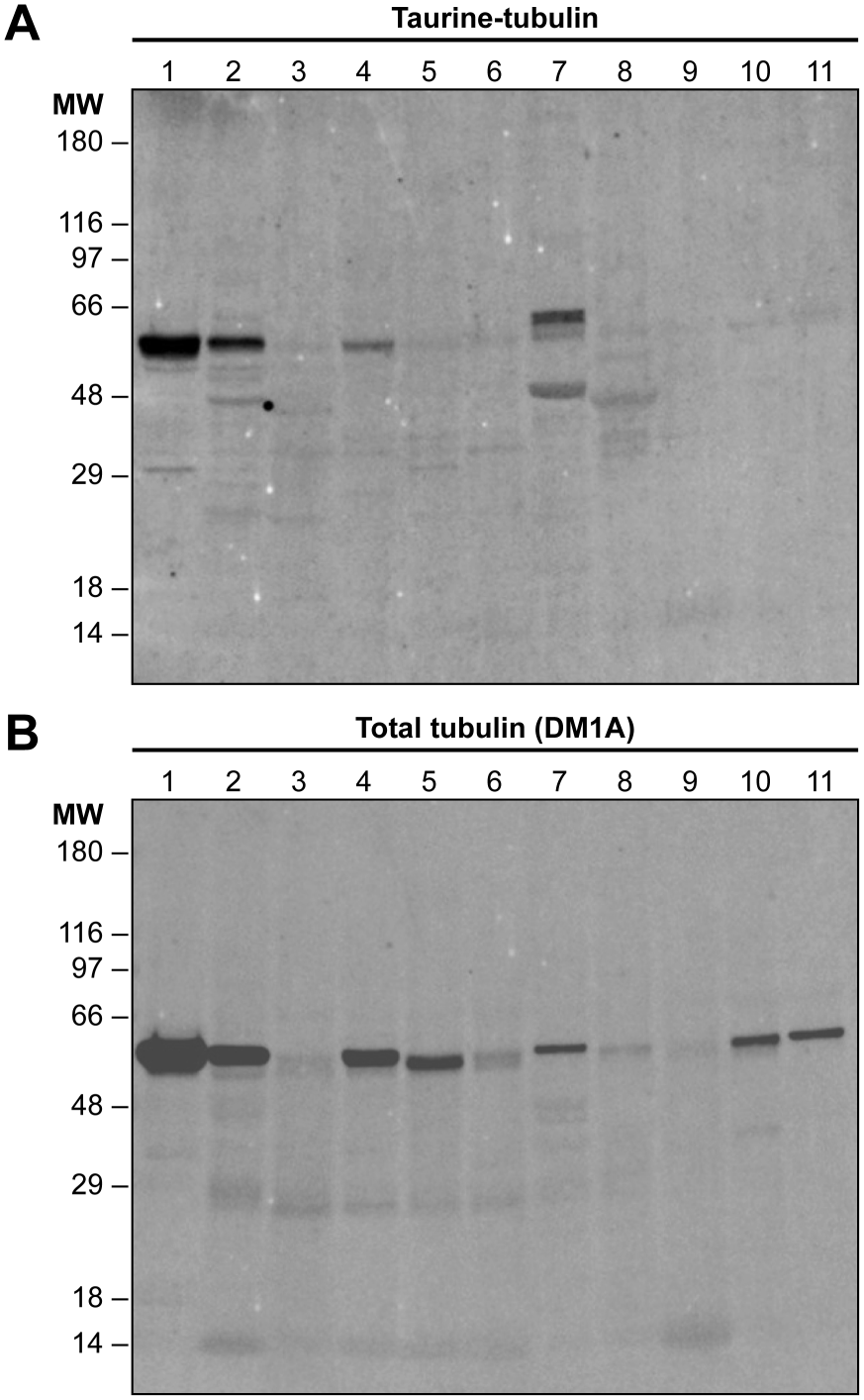
Western blot shows the distribution of taurine-tubulin in rat tissues. Insta-Blot of rat tissues was stained with anti-taurine-tubulin Ab or with anti-alpha tubulin (DM1A). Tissues were: 1. Brain, 2. Heart, 3. Small Intestine, 4. Kidney, 5. Liver, 6. Lung, 7. Skeletal Muscle, 8. Stomach, 9. Spleen, 10. Ovary, 11. Testis

To further map the distribution of taurine-tubulin, a whole-body sagittal section of a P1 mouse pup was immunostained with anti-taurine-tubulin, and with anti-detyrosinated (de-tyr) tubulin for comparison. The results are in Figure 3, with control containing no added primary Ab. It is clear that muscle and nervous system (spinal cord (#1) and dorsal root ganglia (#3) in the figure) are among the main stained tissues, repeating the Western results. Taurine-tubulin antibody stains skeletal (#2, #4), cardiac, (#7) and smooth muscles (seen surrounding the stomach and intestines). The de-tyr-tubulin antibody only dimly stains skeletal muscle and heart. In contrast, de-tyr-tubulin antibody does stain the spinal cord; however, the diffuse staining pattern with de-tyr-tubulin is distinct from the taurine-tubulin antibody. Both antibodies stain the dorsal root ganglia, but also with differences in patterns of stain.

**Figure 3.**
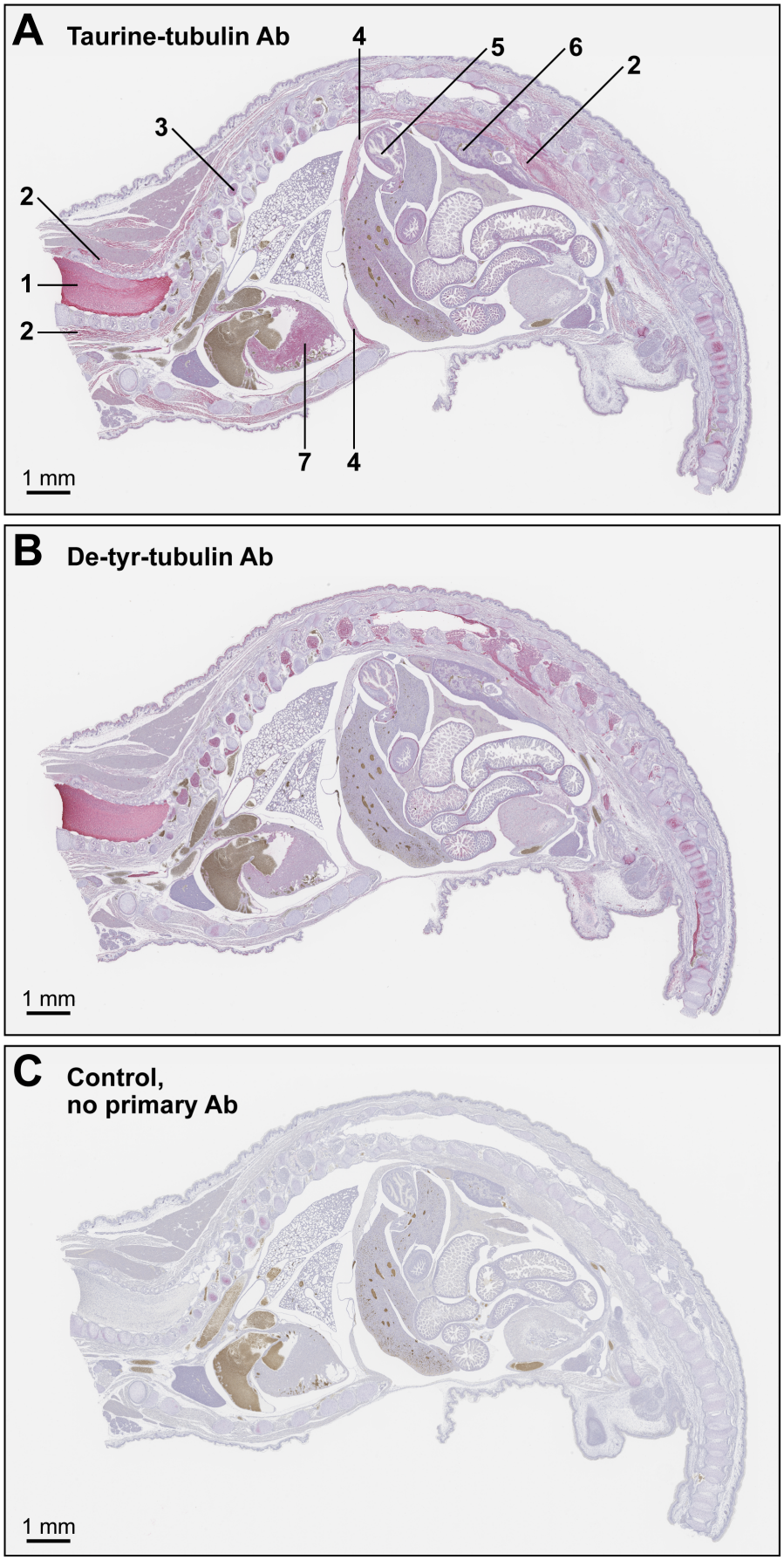
Whole-body sections of mouse pup reveal detailed tissue distributions of taurine-tubulin. Sagittal sections of a P1 mouse pup were immunostained with: A. Anti-taurine-tubulin; B. Anti-de-tyr-tubulin; or C. no primary antibody. The tissues indicated in panel A are: 1. Spinal cord; 2. Skeletal muscle; 3. Dorsal root ganglia; 4. Diaphragm; 5. Stomach; 6. Kidney; 7. Heart.

Figure 4 shows higher magnification views of the heart and spinal cord, compared to Figure 3, as well as coronal sections of the brain, contrasting anti-taurine-tubulin and anti-de-tyr-tubulin staining. Figure 4A shows heart stained by both antibodies, emphasizing the abundance of taurine-tubulin staining compared to the relatively sparse de-tyr-tubulin staining in the myocardium of the ventricle. Figure 4B shows the spinal cord, which is strongly stained by both antibodies, but with different patterns. Taurine-tubulin staining is stronger on the lower (ventral) and upper (dorsal) edge of the cord compared to the center, while de-tyr-tubulin staining is fairly uniform throughout. These edge regions are rich in white matter tracts (15), and this suggests that taurine-tubulin is enriched in axons or glial processes compared to the central region of the cord, similar to other tubulin PTMs (16). In both Figures 4A and 4B, striated muscles around the heart or spinal cord are strongly stained for anti-taurine-tubulin but only faintly so for anti-de-tyr-tubulin. Coronal sections of the brain are shown in Figure 4C, and are strongly stained by both antibodies, but the figures highlight the regional staining of the taurine-tubulin antibody compared to the more general staining of the de-tyr-tubulin antibody. Strong taurine-tubulin antibody staining is observed in the cerebral cortex and the corpus callosum, and the staining pattern highlights fiber tracts, including the fimbria adjacent to the hippocampus and internal capsule adjacent to the thalamus. Note the staining of muscles around the brain by the taurine-tubulin antibody.

**Figure 4.**
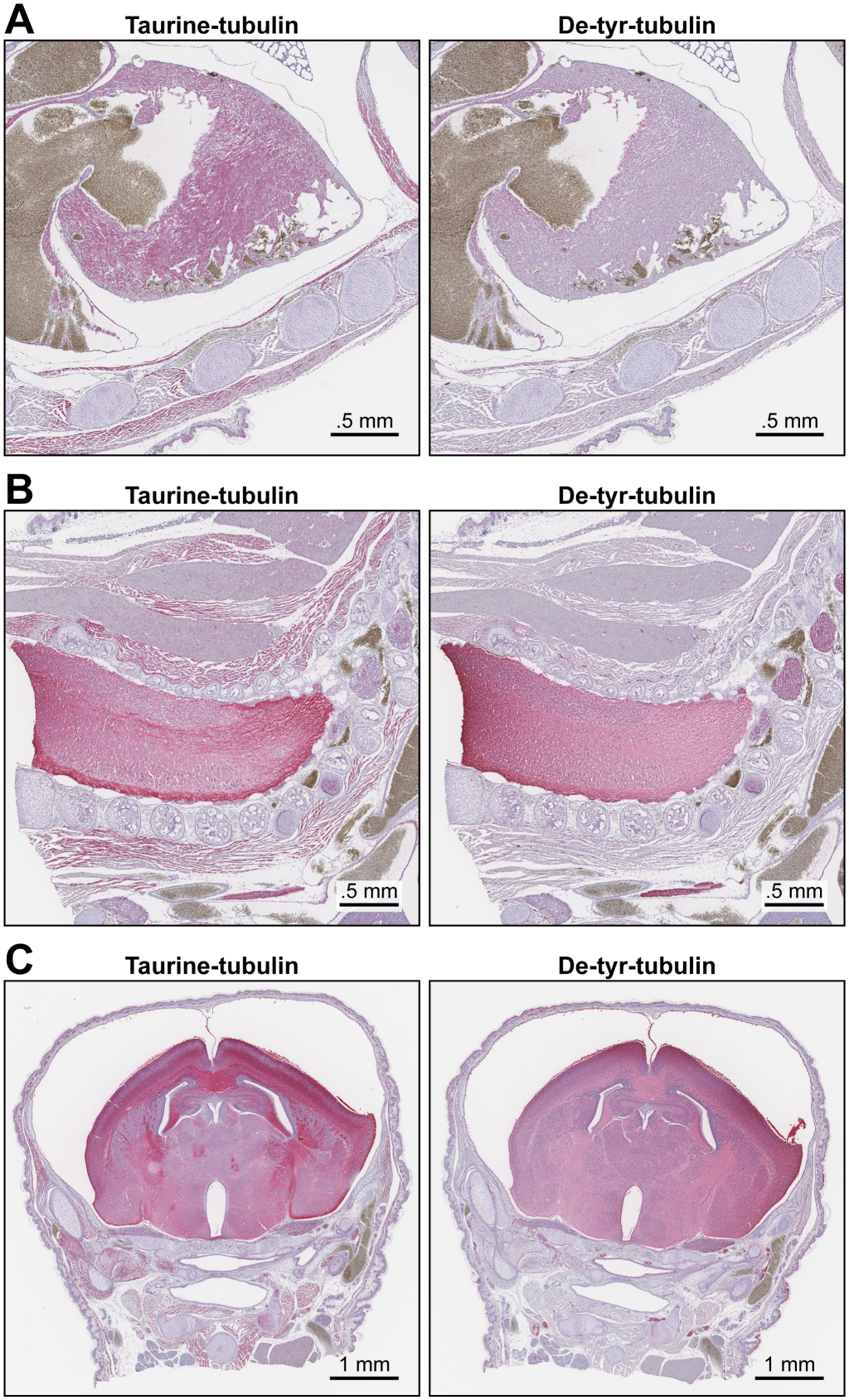
Enhanced view of heart, spinal cord, and brain demonstrate different staining patterns of taurine-tubulin and de-tyr-tubulin. **A.** Heart. The ventricular and atrial myocardium is shown, stained more strongly for taurine-tubulin than for de-tyr-tubulin. Skeletal muscle in the body wall below the heart also stains more strongly for taurine-tubulin. **B**. Spinal cord is strongly stained by both antibodies, but with different patterns. White matter tracts in the lower (ventral) and upper (dorsal) edge of the cord are more strongly stained for taurine-tubulin than the center, but staining is more uniform for de-tyr-tubulin. Skeletal muscle both below and above the spinal cord is more strongly stained for taurine-tubulin than for de-tyr-tubulin. C. Brain coronal sections are strongly stained by both antibodies, but the patterns are different. Taurine-tubulin staining is strong in the cerebral cortex, arching across the top of the brain, and is stronger in the corpus callosum, the fiber tract connecting the two hemispheres, and other fiber tracts, including the fornix and internal capsule.. All of these structures are less strongly stained for de-tyr-tubulin.

These results show that this antibody selectively binds to alpha tubulin with taurine PTM at the carboxyl terminus of the CTT. It stains Westerns and formalin-fixed paraffin-embedded tissue, and reveals taurine-tubulin in all three types of muscles (skeletal, cardiac, and smooth muscles) and both central nervous system (brain and spinal cord) and peripheral nervous system (dorsal root ganglia). Staining is distinct from that of de-tyr-tubulin but sometimes overlapping.

## Experimental Procedures

### Peptides

All peptides were obtained from Peptides International (Louisville KY), and confirmed by mass spectrometry,

### Antibodies

Anti-alpha tubulin (DM1A mouse MAb) was obtained from Sigma Chemical Co (St Louis MO).

Anti-de-tyrosinated (de-tyr) tubulin used was a recombinant rabbit antibody, RM444, available from RevMAb Biosciences (Burlingame, CA), and supplied by a generous gift from Dr. Ryoma Ohi at University of Michigan (currently University of New Mexico).

Anti-taurine-tubulin was an antigen-purified rabbit polyclonal obtained from New England Peptide (Gardner, MA). The antibody was produced against a peptide with the sequence of the C-terminus of alpha tubulin TUBA1A, with an N-terminal cysteine added for conjugation and taurine substituted for the tyrosine that is the genetically coded carboxyl terminal residue: N-CEGEEEGEE-taurine

Rabbit serum was negatively selected by absorption to a column of -CEGEEEGEEY, followed by positive absorption to a column of the antigen -CEGEEEGEE-taurine.

### Animal Use Statement

A fixed P1 mouse pup was obtained from the laboratory of Drs. May Malicdan and William Gahl (NHGRI, NIH). All animal procedures and euthanasia used to generate these tissues were performed in accordance with the NIH Guide for the Care and Use of Laboratory Animals and were approved by the NHGRI Animal Care and Use Committee G-14-3. Because the receiving laboratory exclusively used post-mortem, fixed specimens, a separate Animal Study Proposal was not required for the microscopy experiments.

### Mouse sections and immunostaining

The fixed P1 mouse pup was sent to Histoserv (Germantown, MD) for sectioning and immunostaining. Sagittal sections were prepared of the whole body, as were coronal sections of the head. Sections were stained with anti-taurine-tubulin or anti-de-tyr tubulin on sequential sections. The antibodies were revealed with anti-rabbit secondary antibodies labeled with alkaline phosphatase, and developed with Vector Red.

### Peptide-protein crosslinking

Conjugates of peptides to bovine serum albumin (BSA) were produced with the click-chemistry technology of Solulink (San Diego), now available through Vector Laboratories (Newark CA). The peptides were the C-terminal sequence of TUBA1A terminated with tyrosine (-CEGEEEGEEY), or with the terminal tyrosine substituted by taurine (-CEGEEEGEE-taurine) Peptides were conjugated with succinimidyl 6-hydrazinonicotinate acetone hydrazone (S-HyNic, Solulink product S-1002-105) according to company protocols, and purified by desalting over BioGel P2 (BioRad Laboratories, Hercules CA). BSA was conjugated with succinimidyl 4-formylbenzonate (S-4FB, Solulink product S-1004) also according to company protocols, and purified by desalting over BioGel P6 (BioRad Laboratories, Hercules, CA). Peptide- and BSA-conjugates were combined to allow linkage to occur at approximate stoichiometry = 1, and desalted over BioGel P6.

### Western blots

Commercially prepared Western blots of rat tissues were obtained as Insta-Blots, from Imgenex (San Diego, CA 92121, USA). Blots were blocked with 1% BSA in Tris-buffered saline (TBS), and stained with anti-taurine-tubulin, and anti-alpha tubulin (DM1A), both at ∼0.5 μg/ml in block solution. Following 3 x destain with TBS, the blot was stained with fluorescent secondary antibodies: Anti-rabbit IgG-Alexa Fluor 555 (Invitrogen A31572,, Eugene OR) and Anti-mouse IgG-Alexa Fluor 488 (Invitrogen A11001, Eugene OR). Following 3 x destain in TBS, the blot was scanned with a fluorescence scanner (Azure Biosystems, Dublin, CA).

## Acknowledgements

The author thanks Drs. May Malicdan and William Gahl (NHGRI), for supplying the fixed P1 mouse pup for this work. The author also thanks Dr. Elijah Edmondson (FNL, NCI) for discussion and suggestions for the paper.

This work was supported by the Intramural Research Programs at the *Eunice Kennedy Shriver* National Institute of Child Health and Human Development, NIH, Bethesda MD, 20892.

The contributions of the NIH author are considered Works of the United States Government. The findings and conclusions presented in this paper are those of the authors and do not necessarily reflect the views of the National Institutes of Health or the U.S. Department of Health and Human Services.

